# A scalable Bayesian structural equation modeling framework for joint gene regulatory network reconstruction and eQTL mapping

**DOI:** 10.64898/2026.12.17.774975

**Authors:** Bjarke Grove Poulsen, David López Carbonell, Emre Karaman

**Author notes:** Corresponding author: Bjarke G. Poulsen; Center for Quantitative Genetics and Genomics, Aarhus University, C. F Møllers allé 3, Aarhus C, Denmark;.

## Abstract

A detailed understanding of how genetic variation at the DNA level translates into phenotypic variations at complex traits may help identifying novel genes that are targets for drug development in human medicine, or are targets for selection decisions in animals and plants. Network inference methods arise naturally to reveal complex relationships among the genes gene regulatory networks, as well as between genes and DNA segments. In this study, using simulations and real data, we propose a Bayesian graphical method based on structural equation models, and introduce the associated software tool, GRN.jl, for simultaneous gene regulatory network inference and eQTL mapping at scale. We compared the accuracy and time use with those for the state-of-the-art alternative, ssemQr, and found that GRN.jl was better at reconstructing the gene regulatory network for gene-gene effects, and competitive for finding eQTL. Meanwhile, the median computation times of GRN.jl relative to those of ssemQr was approximately 14-fold. We also showed using real data that GRN.jl finds eQTL similar to the classical genome-wide association approach for gene expressions, while being more conservative, which may mean more reliable results.

## Introduction

Complex traits such as growth rate in yeast (Li *et al*. 2018), longevity in *Drosophila melanogaster* (Huang *et al*. 2020), and human body mass index (Wang *et al*. 2019) result from inter-connected networks of genetic and non-genetic interactions, which generate substantial phenotypic variation among their individuals. Revealing the DNA segments (gene expression quantitative trait loci, eQTL hereinafter) that affect gene expressions can promote both the identification of novel genes and the screening for diseases under genetic influence (Anwer *et al*. 2026; Singh *et al*. 2018). Genes’ coexpressions also reflect regulatory relationships between them, and exploiting these relationships (gene regulatory network, GRN hereinafter) may reveal densely interconnected hub genes for undesired phenotypes that can serve as targets for drugs or gene therapy (Yu *et al*. 2017), or as indicators for difficult-to-measure traits in breeding populations.

Despite the advances in high-throughput technologies for data generation at multiple biological layers (Cai *et al*. 2013), the knowledge on how eQTL influence phenotypic variations of complex traits remains limited. Given that the majority of trait-associated DNA segments identified via genome-wide association studies are located in the non-protein-coding parts of the genome, they are likely to affect phenotypic variation through transcriptional regulation rather than direct alterations to protein structure (Hindorff *et al*. 2009; Fagny *et al*. 2017; Pallares *et al*. 2025).

The classical approach to locate eQTL is to test for associations between single-nucleotide polymorphism (SNP) markers and expression levels of a gene (Zhang and Zhao 2023). This approach results in a large number of pairwise SNP-gene tests per gene, which greatly increases the risk of false positives unless the multiple testing is aptly corrected for (Sul *et al*. 2015). Alternatively, network inference methods arise naturally as a tool to reconstruct the regulatory relationships between genes, and eQTL can potentially be identified with a higher power using methods that jointly infer GRN and map eQTL than with the classical approach (Zhou and Cai 2020, 2021). Studies using gene expression and SNP data typically involve a few hundred sample sizes which is much fewer than the number of estimable parameters. This challenges statistical inferences because unrestricted maximum-likelihood estimators have an infinite number of estimates. One solution to ensure that parameter estimates are unique is to apply regularization using approaches such as ridge regression or Bayesian Lasso (Gianola 2013). By expectation, a GRN is a sparse network as the expression of a gene is affected by only few other genes (Liu *et al*. 2008; Zhou and Cai 2020; Castro *et al*. 2019; Arnone and Davidson 1997). However, neither ridge regression nor Bayesian Lasso guarantee sparsity.

Maximum likelihood based algorithms (Liu *et al*. 2008; Cai *et al*. 2013) developed within the structural equation modeling (SEM) framework, especially the sparsity-aware maximum likelihood (SML) algorithm (Cai *et al*. 2013) can significantly reduce the number of parameters to be estimated and accommodate general directed networks, that is both acyclic (recursive) and cyclic (non-recursive) structures. However, GRN reconstruction in Liu *et al*. (2008) and Cai *et al*. (2013) was limited to modeling relationships among genes while relying on pre-identified eQTL set. Even then, SML algorithms may scale poorly beyond relatively small networks (Zhou and Cai 2021).

For simultaneous GRN reconstruction and eQTL mapping, Zhou and Cai (2021) developed a sparsity-aware SEM algorithm (SSEMQ), and showed that it outperformed several existing methods in both network reconstruction and eQTL detection power. The SSEMQ algorithm implemented in `R` package (R Core Team 2020), `ssemQr`, inherits some computational scalability limits of the SML algorithms that make it unfeasible for large-scale analysis. Hence, a preliminary data filtering step at the genes-level and SNPs-level is needed to keep the analysis at a computationally feasible size. This was achieved in the study of Zhou and Cai (2021) on GTEx v6p data set of human breast tissues (Lonsdale *et al*. 2013) by keeping only the genes with certain levels of expression (average RPKM ≥ 0.1) and coefficient of variation (CoV ≥ 1.0), and keeping only the SNPs within 1 Mbps of retained genes that pass a frequency filter (MAF > 5%) and a loose association screen (FastQTL P < 0.10). Although they reduce the computational burden, pre-filtering steps with rather arbitrary thresholds can effect the network coverage, and those thresholds may need to be adjusted within a specific context.

A Bayesian multi-trait phenotypic SEM method (SEM-BayesCΠ) was proposed to jointly model correlated SNP effects across traits when both phenotypic causal networks and SNP-trait associations are of interest (Wang *et al*. 2020). At the core of SEM-BayesCΠ is the BayesC*π* method (Habier *et al*. 2011; Cheng *et al*. 2018), a member of the spike-and-slab methods (George and McCulloch 1993) of “Bayesian alphabet” (Gianola *et al*. 2009) used in genomic prediction (Meuwissen *et al*. 2001) and genome-wide association studies (Fernando *et al*. 2017). If SEM-BayesCΠ is applied to a large number of genes’ expressions treated as phenotypes of different traits, enumerating and jointly estimating all SNP-gene (i.e., eQTL) inclusion states scales exponentially, restricting the method to low-dimensional gene sets. Furthermore, unlike the general directed networks supported by SML and SSEMQ, SEM-BayesCΠ requires that the gene-gene interactions are pre-identified, and restricts the network to a directed acyclic structure.

In this paper, we demonstrate the use of a Bayesian spike-and-slab method (George and McCulloch 1993), adapted from (Habier *et al*. 2011) for joint GRN reconstruction and eQTL mapping, allowing for both acyclic and cyclic structures (Saedi 2025). The spike-and-slab methods rely on mixtures of priors, apply regularization, and enforce sparsity via variable selection (inclusion state). Hence, the sparsity of the GRN is supported by the data, rather than being partly enforced by the thresholds at a pre-filtering step, or restricted to only directed acyclic structures. We also demonstrate the use of an open source, fast, and memory-efficient software tool, `GRN.jl`, implemented in the Julia language (Bezanson *et al*. 2017), as an alternative to `ssemQr` (Zhou and Cai 2021) for real data analysis at scale.

## Materials and methods

In the following sections, we first describe the statistical models and methods, followed by the simulated data sets and performance metrics for benchmarking our proposed software tool `GRN.jl` with `ssemQr` (Zhou and Cai 2021), and finally the analysis of a publicly available fruit fly (*Drosophila melanogaster*) dataset (Pallares *et al*. 2025). The purpose of the simulated data was to benchmark the predictive power and computational costs of two GRN models in `GRN.jl` against the established method SSEMQ implemented in the R (R Core Team 2020) package `ssemQr` (Zhou and Cai 2021). This benchmark was performed across different numbers of SNPs and observations. The purpose of the real data analysis was not to draw biological inferences, but to show that GRNs can be reconstructed and eQTL can be mapped in large and complex datasets of real-world, using `GRN.jl`. No ethical approval was required because the analyses were based on either simulated data or publicly available data.

### The GRN model

We used the following model to jointly infer GRN and eQTL using expression and single nuclear polymorphism (SNP) data (Liu *et al*. 2008; Cai *et al*. 2013; Zhou and Cai 2021):

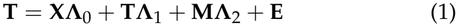

where **T** is an *N* × *Q* matrix of expression levels, **X** is an *N* × *C* design matrix for group-level effects, **Λ**_0_ is a *C* × *Q* matrix of group-level effects, **Λ**_1_ is a *Q* × *Q* matrix of regulatory effects of genes (zero-valued diagonal, **B** in Zhou and Cai (2021)), **M** is an *N* × *K* matrix of genotypes, **Λ**_2_ is a *K* × *Q* matrix of regulatory effects from SNPs (**F** in Zhou and Cai (2021)), and **E** is the matrix of residuals (*N* × *Q*). The model was then fitted by using different priors for the effects in **Λ**_1_ and **Λ**_2_, resulting in either a Bayesian spike-and-slab (BSS) model or a Bayesian Lasso (BL) model.

#### Bayesian spike-and-slab: BSS

The BSS method only assigns non-zero values to a fraction of the potential estimates based on signals from the data (Mitchell and Beauchamp 1988; George and McCulloch 1993), fitting nicely to the analyses where parameters vectors are expected to be sparse and *a priori* knowledge for the sparsity pattern is limited. To illustrate the BSS method for GRN inference, we re-write Equation 1 gene-wise using indicator variables for the elements in **Λ**_1_ and **Λ**_2_:

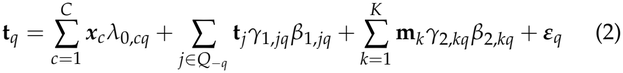

where **t**_*q*_, **t**_*j*_, **x**_*c*_, **m**_*k*_, and ***ε***_*q*_ are column vectors from matrices **T, T, X, M**, and **E** in Equation 1, respectively; *Q*_−*q*_ is the set of all genes other than the *q*’th; *γ*_1,*jq*_*β*_1,*jq*_ = *λ*_1,*jq*_ is the regulatory effect of gene *j* on the *q*’th gene; *γ*_1,*jq*_ is an indicator variable that is zero if the *j*’th gene has no effect on the *q*’th gene and one otherwise, *γ*_2,*kq*_*β*_2,*kq*_ = *λ*_2,*kq*_is the regulatory effect of SNP *k* on the *q*’th gene; *γ*_2,*kq*_ is an indicator variable that is zero if the *k*’th SNP has no effect on the *q*’th gene and one otherwise, 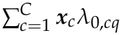 is the sum of fixed effects influencing the expression of gene *q*, and ***ε***_*q*_ is the vector of residuals.

The group-level effects were assigned flat priors, *p*(*λ*_0,*cq*_) ∝ 1, such that they were able to freely capture non-genetic information in the data. The gene-level residual variances were assigned scale inverted chi-square priors: 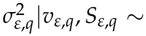 scale-inv-*χ*^2^ (*v*_*ε,q*_, *S*_*ε,q*_), where *v*_*ε,q*_ is the degrees of freedom and *S*_*ε,q*_ is the scale parameter. While *β*_1,*jq*_ and *γ*_1,*jq*_ were sampled independently, the combined prior for *λ*_1,*jq*_ was:

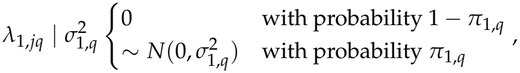

where *π*_1,*q*_ is the probability of non-zero gene-gene effects (mixing proportion). Similarly, the combined prior for *λ*_2,*kq*_ was:

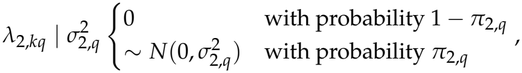

where *π*_2,*q*_ is the mixing proportion for eQTL effects. The variances of gene-gene and eQTL effects, 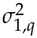 and 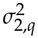 respectively, were assigned scale inverted chi-square priors similar to the prior for the residual variances: 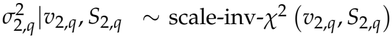 and 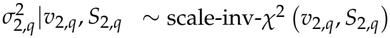. Finally, the mixing proportions, *π*_1,*q*_ and *π*_2,*q*_, were assigned conjugate Beta prior distributions: *π*_1,*q*_, *π*_2,*q*_ | *a, b* ∼ Beta(1, 1), which corresponds to a non-informative Uniform(0, 1) prior.

In this study, all analyses with the BSS method used the default priors, which are 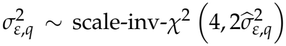, where 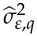 is the gene-specific residual variance from ordinary least-squares models with a general mean only, and 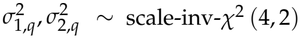 .

#### Bayesian Lasso: BL

The BL method was also included as the Lasso family of methods appears as the method of choice in many GRN reconstruction studies (e.g., Li *et al*. 2020). The BL method contains the same terms as the BSS method except that the *λ*_1,*jq*_ and *λ*_2,*kq*_ terms are not split and their priors therefore are different:

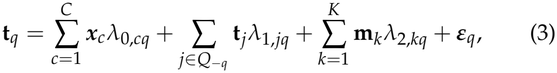

where everything is as defined for Equation 2. The priors for the group-level effects and residual variances were the same as for the BSS method, while we assigned independent Laplace priors to the *λ*_1,*jq*_ and *λ*_2,*kq*_ effects (Park and Casella 2008). More specifically, their priors were: 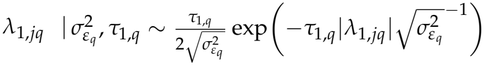 and 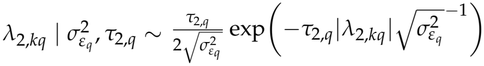, where *τ*_1,*q*_ > 0 and *τ*_2,*q*_ > 0 are the Lasso shrinkage parameters for gene *q*. The shrinkage parameters were assigned Gamma priors: 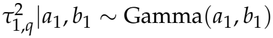 and 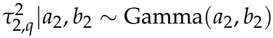 (Park and Casella 2008), where *a*_1_ and *a*_2_ are shape parameters and *b*_1_ and *b*_2_ are rate parameters. The default values for these shape and rate parameters were chosen such that the priors provided weak informativeness over the shrinkage levels: *a*_1_, *a*_2_ = 1 and *b*_1_, *b*_2_ = 10^−3^. In this study, the BL method always used the default priors.

### Comparison between GRN.jl and the ssemQr R package using simulated data

#### Data simulation

We compared three methods implemented in `ssemQr` (SSEMQ) and `GRN.jl` (BSS and BL) based on how accurately they recover simulated GRN structures across a full factorial design for five sample sizes, *N* ∈ {10, 100, 500, 1, 000, 5, 000} and five SNP densities, *K* ∈ {250, 500, 800, 1, 000, 5, 000}. All scenarios simulated the expressions of 20 genes. Each scenario was replicated 10 times.

The simulated GRN was generated using the `randomeQTLdata` function in the `ssemQr` R package (Zhou and Cai 2021). This function obtains the simulated gene expressions by ‘back-solving’ from the following equation:

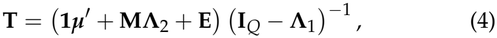

where ***μ*** is a vector of the average expression levels for each of the *Q* genes (a special case of **Λ**_0_ in Equation 1), **I**_*Q*_ is an identity matrix with *Q* rows and columns, **1** is a vector of ones (a special case of **X** in Equation 1), and **T, M, Λ**_1_, **Λ**_2_, and **E** are as defined for Equation 1. To use Equation 4 to obtain gene expressions, every matrix on the right-hand side needs to be identified which is described in the following. Apart from the sample size *N* and the number of SNPs *K*, all simulation parameters were identical across scenarios.

### Gene-gene effects

The matrix with gene-gene effects, **Λ**_1_, was generated for the 20 genes, and the genes were made unable to self-regulate (*diag*(**Λ**_1_) = **0**). First, the target number of non-zero values was drawn from a Binomial (*Q*^2^, *s*/(*Q* − 1)) distribution, where *Q* is the number of genes and *s* = 1.5 denotes how densely the genes are connected (theoretical avg.: 1.6 connections per gene). Second, the locations of the non-zero values were sampled with equal probabilities for the *Q*(*Q* − 1) possible locations. Lastly, the effect size for each non-zero value was sampled from the uniform distribution between 0.15 and 0.30 with a sign that was positive or negative with equal probability.

### Genotypes

Before simulating gene-SNP (eQTL) effects, a genotype simulation was required. `randomeQTLdata` function uses the `R/qtl` R package (Broman *et al*. 2003) for generating the matrix of genotypes, **M**. The *K* SNPs were equally spaced along a single autosome of 100 cM, so the genetic distance between SNPs was 100/(*K* − 1) cM and depended on the number of SNPs. Each SNP was coded as the allele dosage of an arbitrary allele (0, 1, or 2), and the expected allele frequencies were 0.5.

### eQTL effects

Once genotypes were simulated, gene-SNPs could be recreated. The matrix with eQTL effects, **Λ**_2_, was generated using the number of SNPs, *K*, and the number of genes *Q*. To simulate eQTL effects, each gene was first assigned to a window of 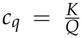 consecutive candidate SNPs, where the first locus in the window was the locus for the gene, *W*_*q*_ = {*q, q* + 1, …, *q* + *c*_*q*_ − 1}. This approach resulted in extensively overlapping windows of consecutive genes for each gene, because the windows of adjacent genes are offset by a single SNP only. This structure was intentional, because the ability for a single SNP to affect multiple adjacent genes enables us to simulate SNP-level pleiotropy. Second, the locations of 3 eQTL were sampled within each window, such that the 3 eQTL were equidistantly located. Third, the effects of the eQTL were drawn from the uniform distribution between 0.15 and 0.30. Finally, to produce genes without regulation by eQTL, a number of genes (drawn from Binomial(*Q*, 0.05)) had all of their eQTL effects set to zero. (theoretical avg.: 1 gene with no eQTL). On average, 19 of the 20 genes were regulated by eQTL, and the genes regulated by eQTL were each affected by 3 eQTL, so **Λ**_2_ was expected to contain 57 non-zero entries.

### Intercepts and residuals

The elements of the vector of the average expression levels, ***μ***, were drawn independently for each gene from the standard normal distribution (*μ*_*q*_ ∼ Normal(0, 1)). Likewise, the elements of the matrix with residuals, **E**, were assumed to be independent and identically distributed, 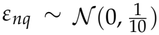 .

#### Model fitting

Analysis with both `GRN.jl` and `ssemQr` used a reduced version of Equation 1, where only group-level effects were general means for the genes. The `ssemQr` implemented SSEMQ method, which was run with the pipeline recommended by its authors (Zhou and Cai 2021) using a 3-step procedure. First, initial estimates were obtained by ridge regression, with the ridge penalties selected by 10-fold cross-validation over a grid of 10 values. Second, the sparsity penalties (*λ, ρ*) were selected over a 10 × 10 grid with `opt.SSEMiPALM`. Third, the final adaptive-lasso model was fitted with `SSEMiPALM` using weights equal to the reciprocal absolute ridge estimates and a maximum of 1,000 iterations. The BSS and BL were fitted with `GRN.jl`, using default software priors. For both methods, the Gibbs sampler was run for 50,000 iterations, with 10,000 were discarded as burn-in and every 10th subsequent draw was retained. No prior information was incorporated, and all SNPs were treated as candidates in all fitted models. All analyses were performed using Intel(R) Core(TM) Ultra 9 285K CPU and 188Gi of RAM memory. Runs in which `ssemQr` stopped with an error or the analyses took more than a week per replicate were recorded as missing.

For methods evaluation, a BSS effect estimate was retained when the corresponding posterior inclusion probability (PIP) was at least 0.90, and was set to zero otherwise. The Laplace prior of BL shrinks effects towards zero but does not set them exactly to zero, leaving posterior means of parameters non-zero, which calls for post-processing for network construction (Li *et al*. 2020). Because this study aims to identify the most relevant associations, only the 10% of entries with the largest absolute posterior mean in each estimated matrix were retained for BL while the rest were set to zero.

The influence of the PIP threshold for the BSS method was evaluated by using a range of PIP thresholds for the scenarios with *K* = 250 SNPs: 0.50, 0.70, 0.90, 0.95, 0.99, and 0.999. For this setup, the set of sample sizes was extended with a set of larger sample sizes of *N* ∈ {10, 000, 50, 000, 100, 000, 500, 000} while the rest of the simulation procedure remained the same.

#### Benchmark

We both investigated the models ability to recover GRN structures and effect sizes of association in GRNs because they serve different purposes. Studies that are interested in GRN structures are generally looking for specific gene or eQTL targets that can be used for understanding biological pathways. Meanwhile, studies whose main interest lies in effect sizes use the full set of effect sizes for predicting phenotypes.

#### Network structure

We evaluated estimated GRNs using the precision, sensitivity, and Matthews correlation coefficient (MCC) for both **Λ**_1_ and **Λ**_2_. All of these statistics use the numbers of true positives (TP), true negatives (TN), false positives (FP), and false negatives (FN). We calculated these statistics using an entry-by-entry approach, where the truth was whether a simulated entry was non-zero or not. The precision 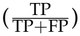 metric denotes whether estimated positives are reliable. The sensitivity 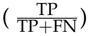 metric denotes whether the GRN model is capable of identifying associations. The MCC statistic is the correlation between predicted and true cases 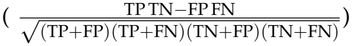, and it is preferred as the main measure because it is robust across scenarios with imbalanced frequencies of cases. The MCC statistic is only high when both the sensitivity and precision is high (Chicco and Jurman 2020). Following Chicco and Jurman (2020), we regarded the MCC statistic as zero when any marginal total of the confusion matrix was zero as well. In these cases, we also regarded the precision metric as zero. For additional statistics such TP, FP, and the F1 score, see Supplementary Material.

#### Effect sizes

We evaluated the estimated effect sizes based on the root mean squared error of simulated non-zero values (RMSE). To illustrate how this metric was calculated, let **A** and **Â** denote a simulated and an estimated parameter matrix (**Λ**_1_ or **Λ**_2_), and *S* is the set of entries with non-zero values in **A**. Then, the RMSE was calculated as 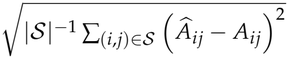, where |*S*| is the number of non-zero entries in **A**. This RMSE approach both penalizes missed associations and ill-estimated values for non-zero entries. The Supplementary Material also contains the Pearson correlations between simulated and estimated effects and the estimation bias (|*S*|^−1^ ∑_(*i,j*)∈*S*_ (*Â*_*ij*_ − *A*_*ij*_)) for simulated non-zero values.

#### Time use

The computing time was measured as the wall-clock time of each complete fitting procedure. Elapsed time was measured for each method’s fitting call. All methods were run using a single CPU thread. To quantify the benefit of multi-threading, the BSS and BL analyses were repeated using four CPU threads.

#### Paired comparisons

Because all methods analyzed the same simulated datasets, comparisons were paired by replicate. Summary statistics comparing the three methods were computed over the datasets for which all of them returned estimates, and paired differences were assessed with two-sided Wilcoxon signed-rank tests.

### Analysis of the fruit fly data

We tested the BSS method on part of the data published by Pallares *et al*. (2025). This dataset consists of 1289 individuals from a large (≈ 10,000 individuals) and outbred population of *Drosophila melanogaster*, where the founders originated from Dutch Global Diversity Lines (Grenier *et al*. 2015) and the population has been kept for 120 generations afterwards. The initial data consisted of 1289 female samples with genotypes at 389,896 loci across chromosomes X, 2, 3, and 4 and 940 samples with log2-transformed gene expressions from 8,391 genes expressed in body tissue and 8,877 genes expressed in head tissue. The genes were scattered across the same chromosomes as the SNP loci. In this study, we only used the gene expressions in the body tissue.

Both the genotype data and gene expression data was subject to quality control and filtering. First, we imputed and phased the SNP genotypes using Beagle v5.5 (Browning *et al*. 2018, 2021) using 10 threads and default parameters otherwise. Afterwards, the phased genotypes were LD pruned using Plink v2.0.0-a.7.13 (Chang *et al*. 2015; Purcell *et al*. 2007), a window size of 4,000 basepairs, a step size of 5 basepairs, and an upper limit for LD of 0.2 (K=2,518). The gene expressions limited to the genes (Q=3,132) that Pallares *et al*. (2025) found to be associated with eQTL, and these gene expressions were globally pruned such that only gene expressions with a correlation less than 0.95 was kept for further analysis (Q=3,092).

The resulting genotypes and gene expressions were used to estimate the GRN and map eQTL using the BSS method. The parameters were estimated using 70,000 iterations of Gibbs sampling with the first 1000 iterations regarded as burn-in and an interleave of 10 iterations. We evaluated the mixing of the chain based on the effective sample size, and we regarded an effect as putative if it was non-zero in more than 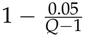 or 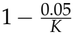 of the saved iterations for **Λ**_1_ and **Λ**_2_, respectively, which is akin to separate Bonferroni corrections for gene-gene effects and eQTL effects.

We compared our estimated eQTL with both the *cis*- and *trans*-eQTL found by Pallares *et al*. (2025). However, since both the estimating models differ between our study and Pallares *et al*. (2025) and our LD pruning was quite extensive, it was unlikely that we regarded exactly the same SNPs as eQTL as they did. Therefore, we instead regarded the results of the BSS method to be in accordance with the results of Pallares *et al*. (2025) if an eQTL reported by our model was in moderate to strong LD (*LD* ≥ 0.5) with an eQTL reported by Pallares *et al*. (2025). Furthermore, rather than checking for associations between all the eQTL reported by Pallares *et al*. (2025), we LD clumped their results such that only the most significant eQTL was kept for any pair between loci in LD larger than 0.5. In the comparison, we followed the approach by Pallares *et al*. (2025), where they define *cis*-eQTL as eQTL that are located less than 10kb from the gene that they regulate.

The GRN estimation took 5 hours and 47 minutes for the fruit fly dataset using 30 threads on the genomeDK high performance computing cluster while writing the results to compressed binary files on a NVMe harddrive that was local to the computation node.

## Results and discussion

### Simulation benchmark

The `GRN.jl` with BSS and BL methods returned results for all 250 simulated datasets, whereas `ssemQr` with SSEMQ method returned results for 160 datasets (64%). The 90 datasets without SSEMQ results reflect two structural failure modes: a) SSEMQ did not converge when *N* = 10 (40 datasets) and b) it ran out of memory when *K* = 5,000 (50 datasets).

#### Recovery of the gene-gene network structure

Across the 160 datasets completed by all three methods, the two `GRN.jl` models reconstructed the gene–gene network **Λ**_1_ more accurately than `ssemQr` model (Figure 1). The MCC statistic was 0.51 ± 0.19 for the BSS method, 0.48 ± 0.13 for the BL method, and 0.34 ± 0.18 for SSEMQ. The MCC statistic was larger for the BSS and BL methods than SSEMQ in 83% and 82% of these datasets, respectively (*p* < 10^−18^ for both comparisons). The larger MCC statistic was due to higher precisions, which was 0.46 ± 0.07 for the BSS method and 0.47 ± 0.10 for the BL method against 0.30 ± 0.14 for SSEMQ (*p* < 10^−18^ for both comparisons). More specifically, SSEMQ reported 62.2 ± 48.1 false-positive edges per dataset compared with 28.5 ± 17.1 false edges for the BSS method and 21.2 ± 3.9 for the BL method. The BSS method also had the highest sensitivity (BSS: 0.72 ± 0.36; BL: 0.59 ± 0.15; `ssemQr`: 0.64 ± 0.26).

**Figure 1.**
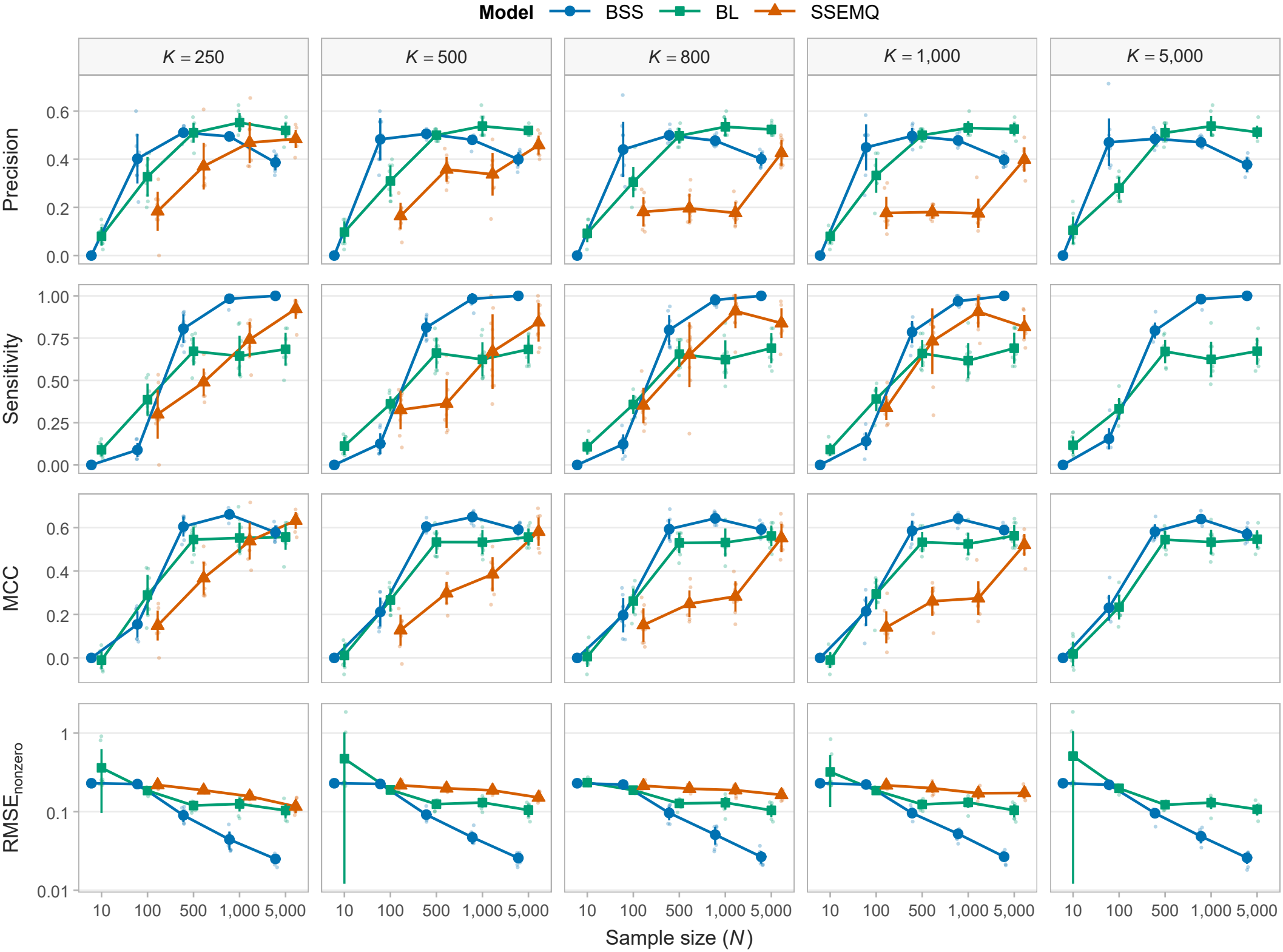
Recovery of the gene regulatory network (**Λ**_1_). The grid of plots stratifies the information based on the calculated statistic (row) and the number of SNPs (column). The x axis represents the sample size. Precision and sensitivity are the ordinary summary statistics for classification. MCC is Matthews correlation coefficient. RMSE is the root mean squared error for true non-zero effects (RMSE, log scale). Colors and symbols denotes different statistical models. BSS is the Bayesian Spike-and-Slab model. BL is the Bayesian Lasso model. SSEMQ is the sparse SEM for eQTL mapping model Zhou and Cai (2021). Error bars denote ±1 SD. Faint dots are individual replicates, while opaque dots are averages.

While the BSS method had the highest average MCC, the ranking of the methods depended on both the sample size and number of SNPs. When both the number of samples and SNPs was small (*N* = 100 and *K* ≤ 1,000), the BL method had the highest MCC followed by the BSS method and SSEMQ (BL: 0.26–0.29; BSS: 0.15–0.21; SSEMQ: 0.13–0.15). The smaller MCC statistic for the BSS method was smaller because the model was conservative at assigning non-zero gene-gene effects which also resulted in lower sensitivities (Figure 1). More specifically, the BSS method had the highest precision of the three methods for those scenarios but also low sensitivities which caused the slightly smaller MCC values for the BSS method than for the BL method (Figure 1). When the number of samples increased to intermediate sizes (*N* = 500 or 1,000), the BSS method had the highest MCC at every SNP density followed by BL and SSEMQ (BSS: 0.59–0.66; BL: 0.52–0.55; `ssemQr`: 0.25–0.54). In these scenarios, the main improvement for the BSS method compared to smaller sample sizes was that its sensitivity increased from 0.12 ± 0.06 at *N* = 100 to 0.80 ± 0.07 at *N* = 500 and 0.98 ± 0.03 at *N* = 1,000. Meanwhile, its precision remained largely unchanged. For the same sample sizes, the precision of SSEMQ deteriorated when the model included more SNPs. For example, when *N* = 1,000, the precision of SSEMQ fell from 0.47 at *K* = 250 to 0.18 at *K* = 800 and 1,000.

When the number of samples was large (*N* = 5,000), the MCCs of the BSS and BL methods were stable across all SNP densities (BSS: 0.58 ± 0.03; BL: 0.56 ± 0.05), whereas the MCC of SSEMQ decreased from 0.63 ± 0.04 at *K* = 250 to 0.52 ± 0.05 at *K* = 1,000. For the BSS method, the sensitivity became saturated at 1.00, while its precision decreased to 0.39–0.40, which indicates that the BSS method starts including spurious associations when the sample size is large. On the other hand, the MCC, precision, and sensitivity of the BL method was due to keeping a fixed fraction of the estimated values (10%) as gene-gene associations. Nevertheless, it supports that this approach can capture real associations, but also that the fraction of inferred gene-gene associations should be based on empirical results in real datasets.

For the scenarios where `ssemQr` didn’t converge (*N* = 10 or *K* = 5,000), the BSS and BL methods behaved differently. When *N* = 10, the BSS method never reported any gene-gene effects which meant that both its sensitivity and MCC were zero, which correctly indicates that the data was insufficient to support any regulatory claims. In contrast, the BL method always reported 40 gene-gene effects by construction with only few true positives (precision: 0.08–0.11). Furthermore, its MCC ranged from −0.01 to 0.02, which shows that the identification of gene-gene effects is largely random. When the number of SNPs was large (*K* = 5,000), the MCC, precision, and sensitivity of the BSS and BL methods were similar to their respective values as when the number of SNPs was intermediate, which shows that the ability to identify gene-gene effects is largely unaffected by the number of SNPs.

#### Gene-gene effect sizes

Common for all models was that the RMSE for gene-gene effects decreased with larger sample sizes, but was largely unaffected by the number of SNPs (Figure 1). In general, the BSS method had the lowest RMSE followed by the BL method and SSEMQ (BSS: 0.098 ± 0.077; BL: 0.136 ± 0.035; SSEMQ: 0.185 ± 0.033; *p* < 10^−22^ for both comparisons). However, when the sample size was small, (*N* = 100), the BL method had the lowest RMSE followed by SSEMQ and the Bayesian methods (BL: 0.19; SSEMQ: 0.22; BSS: 0.22). When the sample size increased, the RMSE of the BSS method decreased to 0.03 (*N* = 500: 0.09; *N* = 1,000: 0.05; *N* = 5,000: 0.03), while the RMSE of the BL method stagnated at 0.10–0.13, and the RMSE of SSEMQ was between 0.12 and 0.20.

#### Detection of eQTL

Across the 160 shared datasets, SSEMQ achieved the highest average MCC followed by the BSS and the BL methods (`ssemQr`: 0.29; BSS: 0.18; BL: 0.16). The MCC of the BSS method only exceeded SSEMQ method in 13% of these datasets. The gap in MCC between the BSS method and SSEMQ was due to a lower sensitivity for the BSS method (BSS: 0.12; `ssemQr`: 0.29) as their precisions were similar and statistically indistinguishable (BS: 0.31, `ssemQr`: 0.32; P = 0.18). Thereby, the BSS method is more conservative than `ssemQr` and requires more data than to identify the same number of eQTL. The BL method was able to obtain competitive MCC scores at smaller sample sizes (*N* ≤ 500) by greedily including eQTL, which resulted in a higher sensitivity (avg: 0.60 for *N* ≤ 500 and 0.75 across all shared datasets) than the BSS method and SSEMQ, but at the cost of consistently having a low precision (avg: 0.04 both for *N* ≤ 500 and across all shared datasets). Although, this was likely an artifact of the post-analysis for the BL method where 10% of SNP-gene effects were regarded as eQTL — the BL method reported between 500 (*K* = 250) and 10,000 (*K* = 5, 000) eQTL per dataset which was much more than the approximately 57 true eQTL.

Cumulatively, the results on identification of gene-gene effects and eQTL both shows that many samples are needed for eQTL detection regardless of the model (Huang *et al*. 2018), and that identification of eQTL requires more samples than identification of gene-gene effects (Figures 1 and 2). None of the methods were able to reliably identify eQTL despite that eQTL were included in the set of SNPs, which can not be guaranteed for analyses of real data. Furthermore, the ability to identify eQTL deteriorated for all models when the number of SNPs increased — for *N* = 5,000, the MCC decreased from 0.84 to 0.54 for `ssemQr` and from 0.77 to 0.24 for the BSS method when increasing the number of SNPs from 250 to 1,000. One reason could be due to the simulation design, where the chromosome length was fixed and adjacent SNPs were in higher linkage disequilibrium, which can hinder the assignment of the real association. For the BSS method, an LD-based SNP filtering prior to analysis may improve the ability to identify regions with eQTL — particularly for dense SNP panels. A selected SNP should therefore be interpreted as representing a genomic region rather than as the causal variant itself (Guan and Stephens 2011). Otherwise, alternative approaches for post-analysis such as aggregating inclusion probabilities across neighboring SNPs may be explored (Fernando *et al*. 2017). Nevertheless, there needs to be further studies on the power to detect eQTL for larger datasets, different GRNs, and different data structures than those investigated in this study.

**Figure 2.**
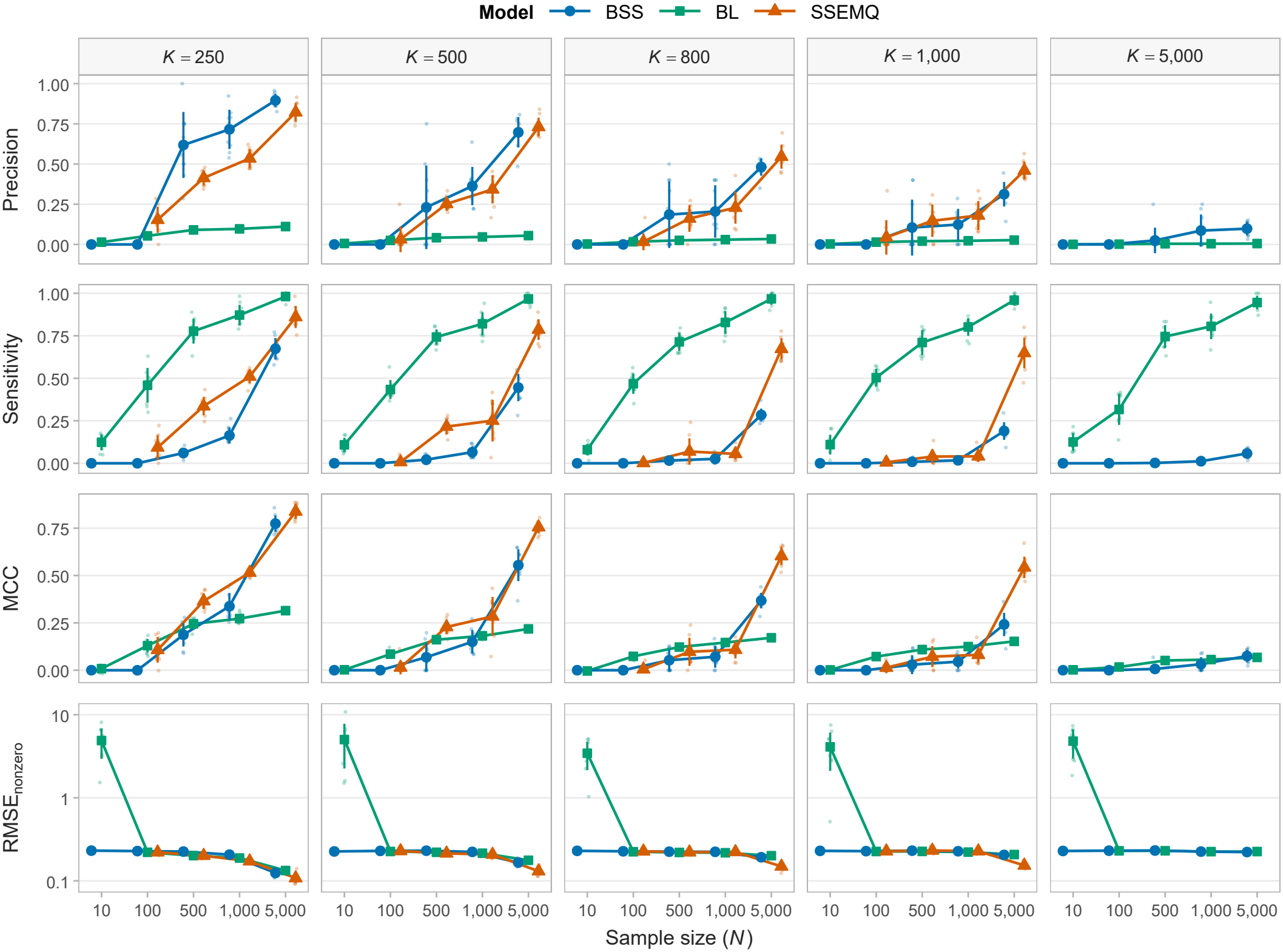
Detection of eQTL and estimation of their effects (SNP-gene effects, **Λ**_2_). The grid of plots stratifies the information based on the calculated statistic (row) and the number of SNPs (column). The x axis represents the sample size. Precision and sensitivity are the ordinary summary statistics for classification. MCC is Matthews correlation coefficient. RMSE is the root mean squared error for true non-zero effects (RMSE, log scale). Colors and symbols denotes different statistical models. BSS is the Bayesian Spike-and-Slab model. BL is the Bayesian Lasso model. SSEMQ is the sparse SEM for eQTL mapping model Zhou and Cai (2021). Error bars denote ±1 SD. Faint dots are individual replicates, while opaque dots are averages.

#### eQTL effect sizes

The eQTL effect sizes were estimated with limited accuracy by all three methods, because most true eQTL remained undetected when the sample size was small or the number of SNPs was large (Figure 2). Across the shared datasets, the RMSE was smallest for `ssemQr` followed by the BL and BSS methods (`ssemQr`: 0.20; BL: 0.21; BSS: 0.21), and the RMSE was smaller for SSEMQ method than the BSS method in 71% of these datasets (*P* < 10^−17^). The differences between RMSEs were small across the models when the sample size was small or intermediate (*N* ≤ 1,000; Figure 2), but the RMSE of `ssemQr` became smaller for the largest sample size (*N* = 5,000; `ssemQr`: 0.11-0.15; BSS: 0.12-0.21; BL: 0.13-0.21). With 5,000 SNPs, the error of the BSS and BL methods remained at 0.22–0.23 for all sample sizes larger than ten. When the sample size was ten, the RMSE of the BL method was 3.4–5.0, which indicates that predictions cannot be made with this few samples.

#### Computational performance

The `GRN.jl` package completed the analysis for BSS and BL methods faster than `ssemQr` completed its analysis (Figure 3). The median speed-up relative to `ssemQr` for the BSS method was 14-fold but ranged from 4 to 124-fold, while it was 15-fold for the BL method and ranged from 3 to 89-fold. The relative time uses were in favor of the BSS and BL methods when the number of SNPs was large. For a small sample size (*N* = 100), the time spent by `ssemQr` increased from 3.6 ± 0.4 to 80.2 ± 6.4 minutes as the number of SNPs increased from 250 to 1,000. Meanwhile, the time used to estimate the parameters of the BSS method increased from 0.25 ± 0.01 to 0.88 ± 0.19 minutes, and the time spent for the BL method increased from 0.26 ± 0.005 to 0.97 ± 0.02 minutes, which means that the time uses for the BSS and BL methods are approximately ^1^/_15_ of the time use of `ssemQr` with 250 SNPs and ^1^/_90_ of its time use with 1,000 SNPs. However, the time improvement over `ssemQr` decreased with larger samples. For the largest sample size (*N* = 5,000), the median speed-up for the BSS and BL methods was only 7 to 11-fold and 3 to 12-fold, respectively. For the scenarios with 5,000 SNPs where `ssemQr` was unable to complete an analysis within the computational resource limits, the BSS method required 3.8 ± 0.4 minutes for 10 samples and 284 ± 45 minutes for 5,000 samples, while the BL method required 3.7 ± 0.1 and 250 ± 19 minutes for the same numbers of samples, respectively.

**Figure 3.**
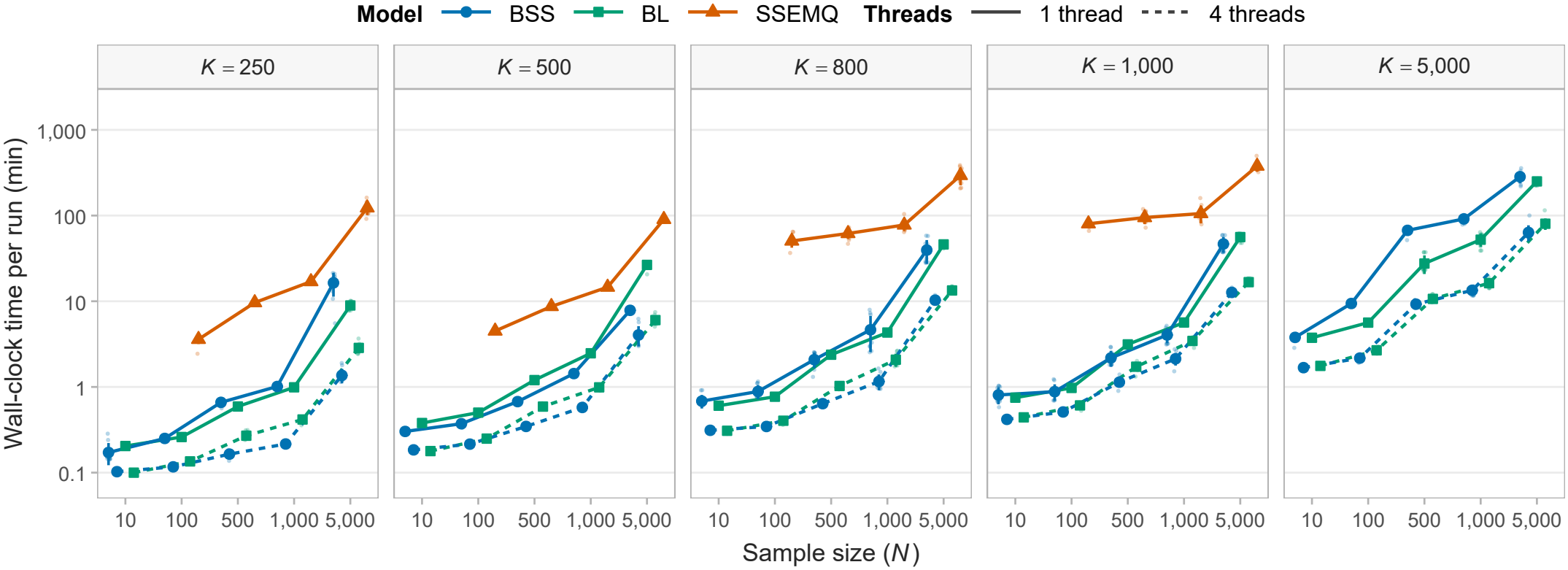
Wall-clock time per complete analysis. Columns of the plot grid is the number of SNPs. The x-axis is the sample size. Colors and symbols denote different models. BSS: the Bayesian spike-and-slab model. BL: the Bayesian Lasso model. SSEMQ: sparse SEM for eQTL mapping model Zhou and Cai (2021). BSS and BL were implemented in GRN.jl julia package. SSEMQ was implemented in `ssemQr` R package. Line types denotes the number of CPU threads where solid is one thread and dashed is four threads. Scenarios in which `ssemQr` was unable to finish within computational limits are not shown.

Using four CPU threads instead of one reduced the computing time of both `GRN.jl` models in all paired runs (Figure 3). The median speed-up was 2.5-fold for the BSS method and 2.1-fold for the BL method. This benefit tended to be larger for larger sample sizes, increasing from 1.9-fold at *N* = 10 to 4.2-fold at *N* = 5,000 for the BSS method and from 2.0-fold to 3.4-fold for the BL method, which likely is due to that the part of Gibbs sampling that writes results to files has not been parallelized, and writing takes a larger proportion of the total time for smaller analyses. Consequently, the benefits of multi-threading is mainly exploited for large analyses, which also is when they are needed the most.

#### Variable selection versus shrinkage

The differences between the BSS and BL methods illustrates the practical value of explicit variable selection. The BL method regularizes the effect sizes but it does not enforce sparsity (Park and Casella 2008; Castillo *et al*. 2015), so declaring associations required an external rule which fixed the number of associations. However, the true density of a network is unknown in real applications, and it is a rather difficult task to post-hoc identify eQTL when all values are non-zero (Koch *et al*. 2020). In contrast, the BSS method inferred the number of associations from the data(George and McCulloch 1993). Both models can be fitted with GRN.jl software. However, the recommendation of either model depends on the final purpose of the application of the results. The BSS method is recommended for network discovery and when false-positive control is required. Conversely, the BL method maybe is suited for situations where network structures are known *a priori* or when the primary objective is accurate effect-size estimation and prediction rather than discrete edge selection. While the latter recommendation is in contrast to the results on RMSEs shown in Figures 1 and 2, those RMSEs were solely based on non-zero entries in the simulated parameter matrices. Moreover, evidence from genome-wide association studies shows that selecting SNP subsets based on likelihood of association or effect size results smaller prediction accuracies than also including unlikely candidate SNPs (Wray *et al*. 2013).

The `GRN.jl` allows for **Λ**_1_ and **Λ**_2_ to have different priors – that is, within a single analysis, **Λ**_1_ can have a spike-and-slab prior and **Λ**_2_ can have a Lasso prior or vice versa. Our results showed that the Spike-and-Slab prior generally performed well for **Λ**_1_, while the preferred prior for **Λ**_2_ depended on the sample size. For the identification of eQTL, the BL method had higher MCCs than the BSS method at every SNP density for *N* = 100 and *N* = 500, and at every SNP density except *K* = 250 for *N* = 1,000, whereas the BSS method was more accurate at every SNP density for *N* = 5,000. A Spike-and-Slab prior on **Λ**_1_ combined with a Lasso prior on **Λ**_2_ may therefore be suitable for smaller studies. The evaluation of these hybrid configurations was outside the scope of this study.

### Analysis of the fruit fly data

The analysis of the *Drosophila melanogaster* set using BSS as implemented in `GRN.jl` yielded both gene-gene associations and eQTL. The posterior means of *π*’s ranged from 0.0004 to 0.0125 (median: 0.0024) for gene-gene effects and 0.0005 to 0.0268 (median: 0.0012) for eQTL-gene effects (Figure 4). Combined with the fact that genes outnumbered SNPs by 3,092 to 2,518, lead to more gene-gene connections than eQTL-gene connections in the GRN (633 vs. 273; Figure 5). This may indicate that our GRN model tends to allocate information to gene-gene effects rather than eQTL-gene effects, which is supported by the analysis of simulated data, where the precision for gene-gene effects decreased with increasing sample size (Figure 1) while the precision increased for eQTL SNP effects when the sample size increased (Figure 2). Furthermore, real GRNs are likely subject to more complex interactions than what we simulated. As an example, gene expressions in inbred fruit fly was influenced by both the sexes of the samples and the presence of the Wolbachia bacteria (Everett *et al*. 2020). Such differences would likely be captured by the gene-gene effects when not included in the fixed effects, because gene expression are regressed onto other gene expressions, and any (incl, spurious) residual covariance would result in an estimate gene-gene association. Most of the identified eQTL were *trans*-eQTL rather than *cis*-eQTL (263 vs. 10; Figure 5). However, this is likely an artifact of the combination between the restrictive LD pruning of the SNP set and the narrow window for defining *cis*-eQTL. In contrast, only 12 of the *trans*-eQTL regulated genes that were located on other chromosomes or arms of chromosomes. Interestingly, 6 of the 12 eQTL that regulated genes on other chromosome arms were located close to the centromeres of chromosomes 2 or 3 (Figure 5).

**Figure 4.**
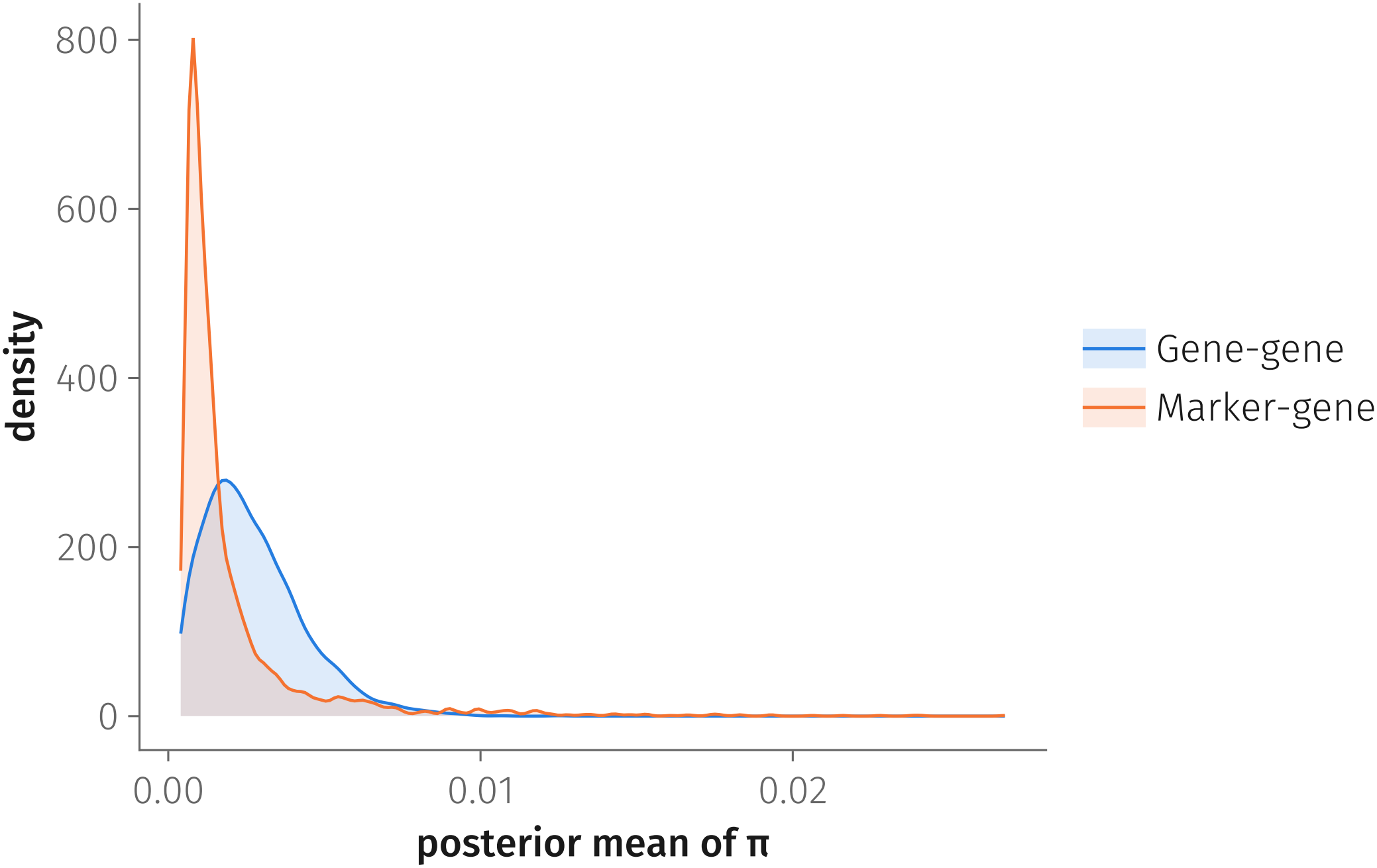
Densities of posterior means of probabilities for gene-gene (blue) and eQTL-gene effects (orange) across genes.

**Figure 5.**
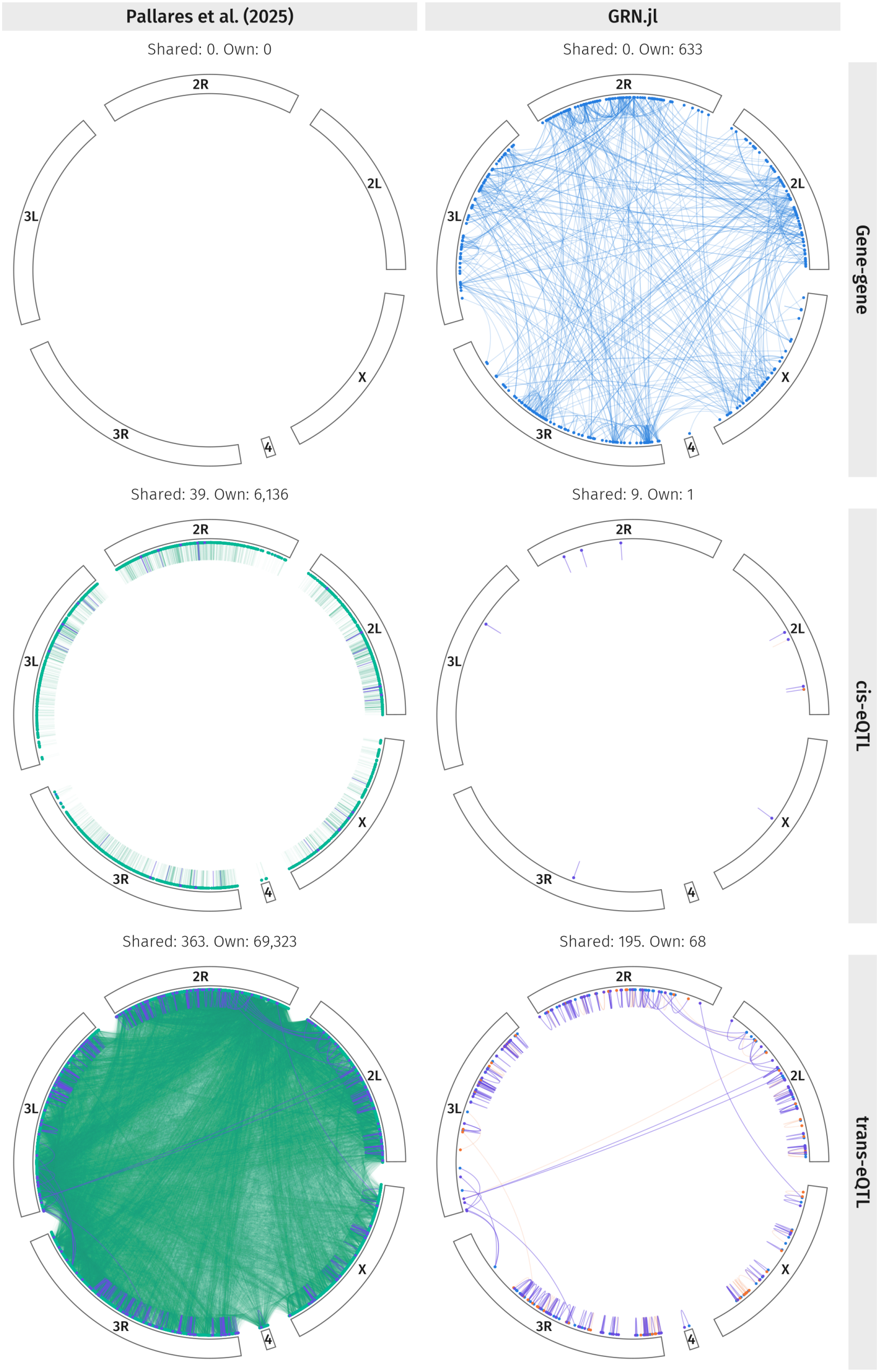
Circular plot for gene-gene effects and gene-eQTL effects. The grid of plot consists of three types of connections (row) and two studies (column). Colors for eQTL denote whether an association was found by Pallares *et al*. (2025) only (green), GRN.jl only (orange), or both (blue). The outer circle denotes the chromosomes 2L, 2R, 3L, 3R, 4, and X. An association was regarded as shared if two eQTLs for the same gene had an LD larger than 0.5. The gene-gene plot for Pallares *et al*. (2025) is empty because their approach for these effects was too different from ours to justify a comparison.

Our GRN model found 10 *cis*-eQTL and 263 *trans*-eQTL, where 9 *cis*-eQTL (90%) and 195 *trans*-eQTL (74%) were shared with Pallares *et al*. (2025), which indicates a high level on concordance. However, since we investigated much fewer markers, we also found much fewer eQTL-gene pairs than Pallares *et al*. (2025) (438,993 vs. 273). Many of the eQTL-gene pairs they found had eQTL that were in high LD and regulating the same gene, and the gene-wise LD clumping of eQTL reduced the number of eQTL to 76,989 eQTL-gene pairs (*cis*-eQTL: 6,175; *trans*-eQTL: 69,686; uncategorized: 1,128) of which 39 of the *cis*-eQTL and 363 of the *trans*-eQTL were shared with our model.

It is very likely to have shared eQTL with a study that finds a vast amounts of eQTL. Therefore, we also examined the the LD between our eQTL and the eQTL from Pallares *et al*. (2025). In general, our eQTL were in very strong LD with the eQTL from Pallares *et al*. (2025) (109 eQTL with *LD* > 0.99; Figure 6), indicating that our methodological approach finds signals that are similar to Pallares *et al*. (2025) from the data, while also proposing novel eQTL for further investigation. Pallares *et al*. (2025) used the classical approach of multiple testing for associations using mixed linear models and correaction of p-values for multiple testing, however, the sheer amount of associations that is found and that many of them are for highly linked SNPs indicates that many associations may be spurious. On the other hand, our model presents a more conservative approach, where much fewer associations is returned, but each likely is more beneficial to pursue. For a more direct comparison, it would be beneficial if our model was run with a much larger SNP set to compare the behaviour across the classical approach and our approach.

**Figure 6.**
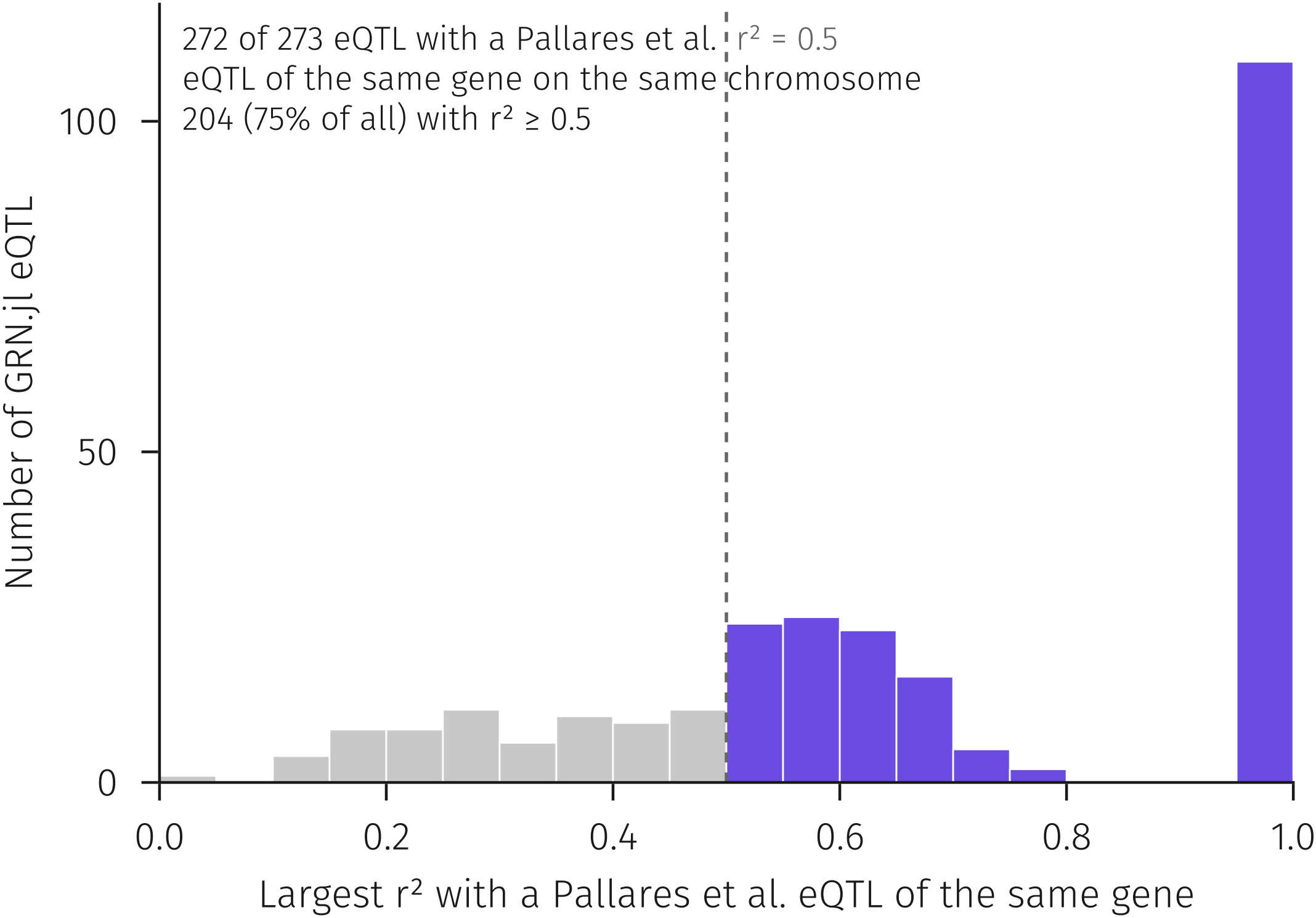
Barplot of number of eQTL found with the GRN.jl package with different linkage-disequilibria with eQTL found by Pallares *et al*. (2025). The vertical dashed bar is the cut-off LD for determining whether a gene-eQTL pair is shared between the two studies.

## Conclusions

GRN.jl provides a unified, scalable framework for joint gene regulatory network (GRN) reconstruction and eQTL mapping within a single Bayesian structural equation model (SEM), overcoming key limitations of currently available tools. By requiring neither pre-identified eQTLs nor a predefined network topology, the software enables unbiased de novo inference while offering the flexibility to incorporate additional fixed effects and layer-specific shrinkage priors—including Bayesian spike-and-slab (BSS) and Bayesian Lasso. Crucially, its efficient implementation scales readily to the dimensions of large empirical datasets. Simulation benchmarks demonstrate that GRN.jl achieves predictive performance comparable or superior to existing software packages with similar capabilities. Finally, application to a real Drosophila dataset confirmed its practical utility, recovering a compact set of eQTLs in which 9/10 cis- and 195/263 trans-eQTLs overlapped with a previous report on the same dataset.

## Data availability

The stable version of GRN.jl is available through Julia languages package manager (Pkg) while the newer version is available at github.com, the fruit fly data is available at https://doi.org/10.17617/3.8JLETW, and the analysis pipeline for the models benchmark is available at github.com and fruit fly data is available at github.com.

## Acknowledgments

The authors used AI to both generate and refine code for GRN.jl, code behind the model benchmark, and the analysis of fruit fly data. After manual prototyping, the vast majority of the GRN.jl package was written with AI support from the Mistral Vibe model through the web interface, while the documentation, Bayesian Lasso (and associated restructuring of GRN.jl), and post-analysis code was written by the Anthropic Opus 5.5 Medium model. When AI wrote code, it was carefully reviewed through VS Code’s source control interface and altered if necessary before implementation. For the model benchmark, we used Anthropic Sonnet 3.5 to enhance benchmark efficiency and reproducibility, process outputs, and improve the manuscript text. For the fruit fly analysis, we used Anthropic’s Opus 5.5 Medium model the same way as for GRN.jl.

## Supplementary Material

This section presents secondary performance measures for the simulation benchmark. Both figures share the layout of Figures 1 and 2. The upper rows refer to the gene regulatory network **Λ**_1_ and the lower rows to the eQTL matrix **Λ**_2_. The evaluation set-up and the definitions of all measures are given in Materials and methods.

### Confusion-matrix components

Figure S1 shows the numbers of true positives, true negatives, false positives and false negatives that underlie precision, sensitivity and MCC. For **Λ**_1_, the three methods controlled the number of reported edges in different ways. BSS adapted the number of reported edges to the data. Its false positives increased with sample size, from none at *N* = 10 to 4.5–6.0 at *N* = 100, 24–26 at *N* = 500, 36–39 at *N* = 1,000 and 47–51 at *N* = 5,000, while its false negatives decreased to zero. BL reported a fixed 40 edges per dataset by construction, so its false positives varied only between 18 and 37. `ssemQr` reported 42–57 false-positive edges at *N* = 100. Its false positives peaked at 153–159 at *K* = 800 and 1,000 with *N* = 1,000, and fell to 31–39 at *N* = 5,000. The number of true negatives mirrors these patterns. For **Λ**_2_, the differences spanned several orders of magnitude. BSS reported at most 6.2 false positives on average in any scenario with *N* ≤ 1,000, and at most 30.5 at *N* = 5,000. BL reported 444–9,993 false-positive eQTL per dataset, approximately 10% of all marker–gene pairs. `ssemQr` reported 3–44. BSS missed most true eQTL until *N* = 1,000. At *N* = 5,000 with *K* ≤ 1,000, it detected 10.7–38.2 of the about 57 true eQTL, compared with 36.6–48.8 for `ssemQr` and 54.1–55.6 for BL.

### F1 score, bias and correlation of effect estimates

Figure S2 shows the F1 score, Bias_nonzero_ and *r*_nonzero_. The F1 score ranked the methods similarly to MCC. For **Λ**_1_, BL had the highest F1 at *N* = 100 (0.33–0.36, *vs*. 0.14–0.21 for BSS and 0.22–0.24 for `ssemQr`), and BSS had the highest at *N* = 500 and 1,000 (0.61–0.66, *vs*. 0.56–0.59 for BL and 0.28–0.57 for `ssemQr`). Over the shared datasets, the mean F1 of BL was slightly higher than that of BSS (0.52 ± 0.11 *vs*. 0.50 ± 0.19; 0.38 ± 0.16 for `ssemQr`), whereas the MCC ranked BSS first. This is because F1 score ignores true negatives. For **Λ**_2_, `ssemQr` had the highest F1 score at *N* = 5,000 (0.54–0.84, *vs*. 0.24–0.77 for BSS and 0.05–0.20 for BL).

The regulatory effects in **Λ**_1_ were estimated with little systematic error by BSS (Bias_nonzero_ 0.013 ± 0.019 over the shared datasets, and within ±0.01 at *N* ≥ 1,000). The bias was larger for BL (0.030 ± 0.028) and `ssemQr` (0.044 ± 0.042; up to 0.08 at *N* = 100). For **Λ**_2_, the bias was negative (indicates underestimation) for all methods (−0.19 ± 0.05, −0.20 ± 0.03 and −0.17 ± 0.06 for BSS, BL and `ssemQr`, respectively). Wherever few eQTL were detected, it was close to the value of the all-zero estimator (about −0.22). Only at *N* = 5,000 was it reduced substantially, to between −0.04 and −0.11 for `ssemQr` and between −0.07 and −0.21 for BSS. The correlation between true and estimated effects of **Λ**_1_ was highest for BSS at *N* ≥ 500. It reached 0.91–0.92 at *N* = 500 and at least 0.98 at *N* ≥ 1,000, compared with 0.83–0.89 for BL and 0.52–0.88 for `ssemQr`. Over the shared datasets, it was 0.82 ± 0.26 for BSS, 0.81 ± 0.11 for BL and 0.64 ± 0.14 for `ssemQr`. For **Λ**_2_, BL had the highest correlation in most scenarios (0.42 ± 0.15, *vs*. 0.38 ± 0.21 for `ssemQr` and 0.21 ± 0.16 for BSS). This is because BSS set undetected eQTL to zero. The correlation is undefined, and not shown, when every true effect was estimated as zero.

#### Choice of the posterior inclusion probability threshold

All BSS results above were obtained by declaring an edge or eQTL present only when its posterior inclusion probability was at least 0.90. Under the fitted model, each selected association has a posterior probability of being null of at most 0.10, so the expected false discovery rate among the selected associations is bounded by 0.10 (Newton *et al*. 2004). The PIP threshold is user defined. GRN.jl was developed to return the full posterior distribution, therefore PIP threshold adjustment can be applied afterwards and does not require refitting the model.

We examined the influence of PIP choice by applying thresholds between 0.50 and 0.999 to simulated datasets with *K* = 250 markers, to the previously examined datasets and others that extends the sample size up to *N* = 500,000 (Figure S3). A threshold of 0.50 yields the median probability model, which is optimal for prediction under fairly general conditions (Barbieri and Berger 2004). Alternatively, associations can be ranked by PIP and added until the posterior expected false discovery rate reaches a prespecified level (Newton *et al*. 2004).

The results showed that determining the optimal PIP threshold depends on the sample size. The number of possible associations also influenced the performance of the PIP; consequently, for a given sample size, the optimal PIP value may differ between **Λ**_1_ and **Λ**_2_. For **Λ**_1_, a threshold of 0.50 performed best at *N* = 100 (MCC of 0.33 *vs*. 0.15 at 0.90), whereas 0.999 performed best at *N* = 5,000 (0.63 *vs*. 0.58) and *N* = 10,000 (0.57 *vs*. 0.53). The same shift occurred at larger sample sizes for **Λ**_2_. 0.50 gave the highest MCC from *N* = 100 to *N* = 5,000, 0.90 at *N* = 10,000, and 0.999 from *N* = 50,000 onwards. When the number of samples is small, relaxing the PIP threshold, even though it may increase the Bayesian FDR, leads to higher MCC metrics due to a sensitivity increase. For **Λ**_2_ at *N* = 1,000, lowering it from 0.90 to 0.50 increased the number of true eQTL detected from 6.4 to 14.9 per dataset and the MCC from 0.26 to 0.38, while the precision changed little (0.60 *vs*. 0.56). Relaxed thresholds also gave the lowest, or equally low, RMSE_nonzero_ at every sample size, because fewer true effects were set to zero. Overall, 0.90 was a reasonable compromise.

The choice of threshold could not, however, compensate for insufficient data. Nor did a stringent threshold eliminate false positives in very large samples. For example, at a threshold of 0.90, the precision decreased from 0.51 at *N* = 500 to 0.29 at *N* = 500,000 for **Λ**_1_ although the sensitivity increased from 0.81 at *N* = 500 to at least 0.98 from *N* = 1,000 onwards. From *N* = 50,000 onwards, the threshold had almost no effect on **Λ**_1_. These false edges therefore had PIPs close to 1 and could not be removed by a stricter threshold. A likely reason is that linkage of non-causal markers with the causal variant generates an statistical association (Kirpich *et al*. 2018), counted as a false positive in our benchmark. The PIP should therefore be interpreted as the evidence that an association is supported by the data under the fitted model.

The threshold thus allows users to tune the analysis to its purpose and to the available sample size, and it can be set differently for **Λ**_1_ and **Λ**_2_. A high value suits the prioritisation of candidates for experimental validation, whereas a lower value suits exploratory screening and small samples. These results should be taken as guidance rather than as optimal values.

**Figure S1.**
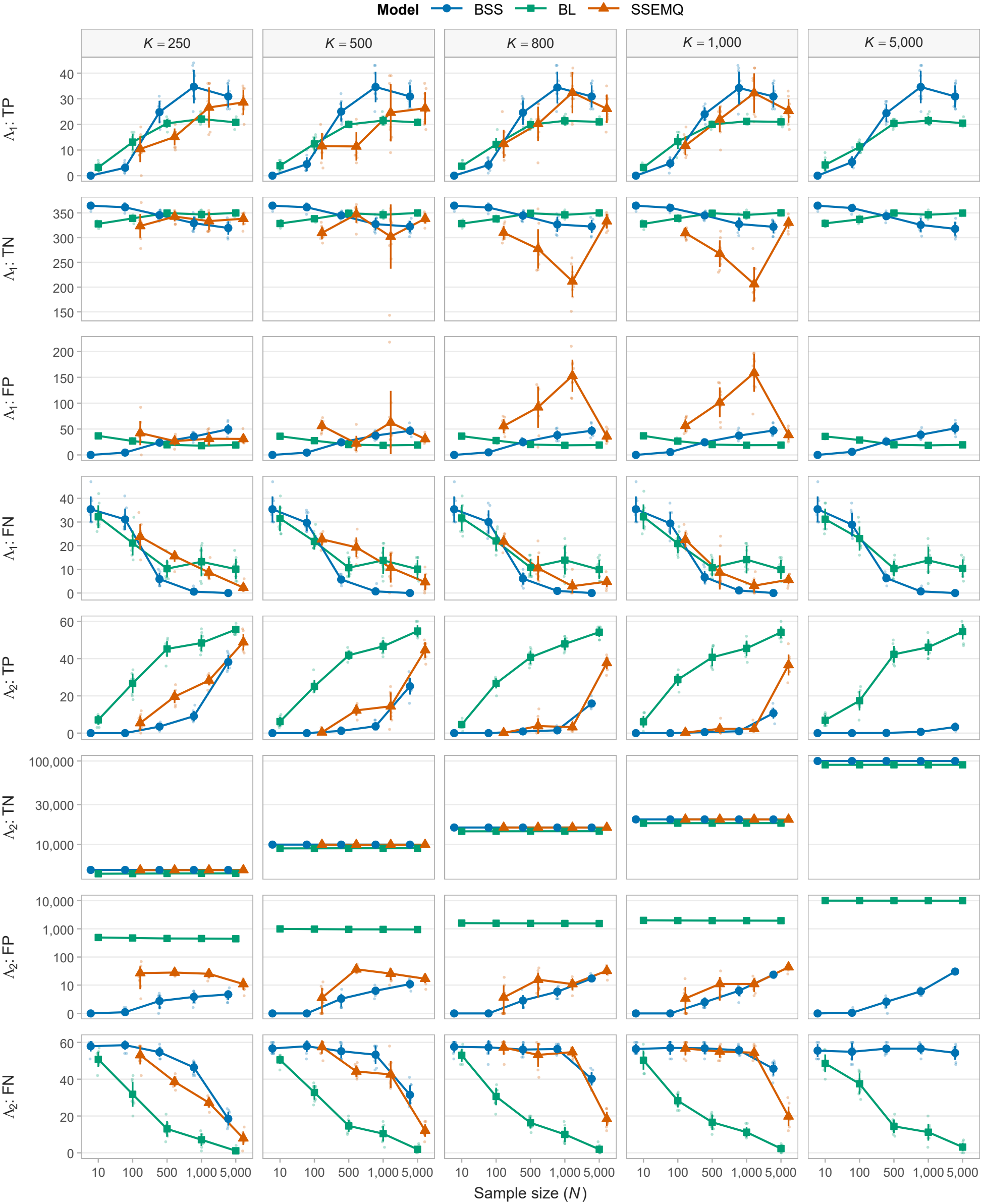
Confusion-matrix components for the gene regulatory network (**Λ**_1_, upper four rows) and the eQTL matrix (**Λ**_2_, lower four rows): true positives (TP), true negatives (TN), false positives (FP) and false negatives (FN) per dataset. For **Λ**_2_, TN is shown on a log scale and FP on a pseudo-logarithmic scale that retains zero counts. Columns correspond to the number of simulated markers (*K*) and the horizontal axis to sample size (*N*). Colors and symbols denotes different statistical models. BSS is the Bayesian Spike-and-Slab model. BL is the Bayesian Lasso model. SSEMQ is the sparse SEM for GRN inference and eQTL mapping (Zhou and Cai 2021). Scenarios in which `ssemQr` returned no output are not shown.

**Figure S2.**
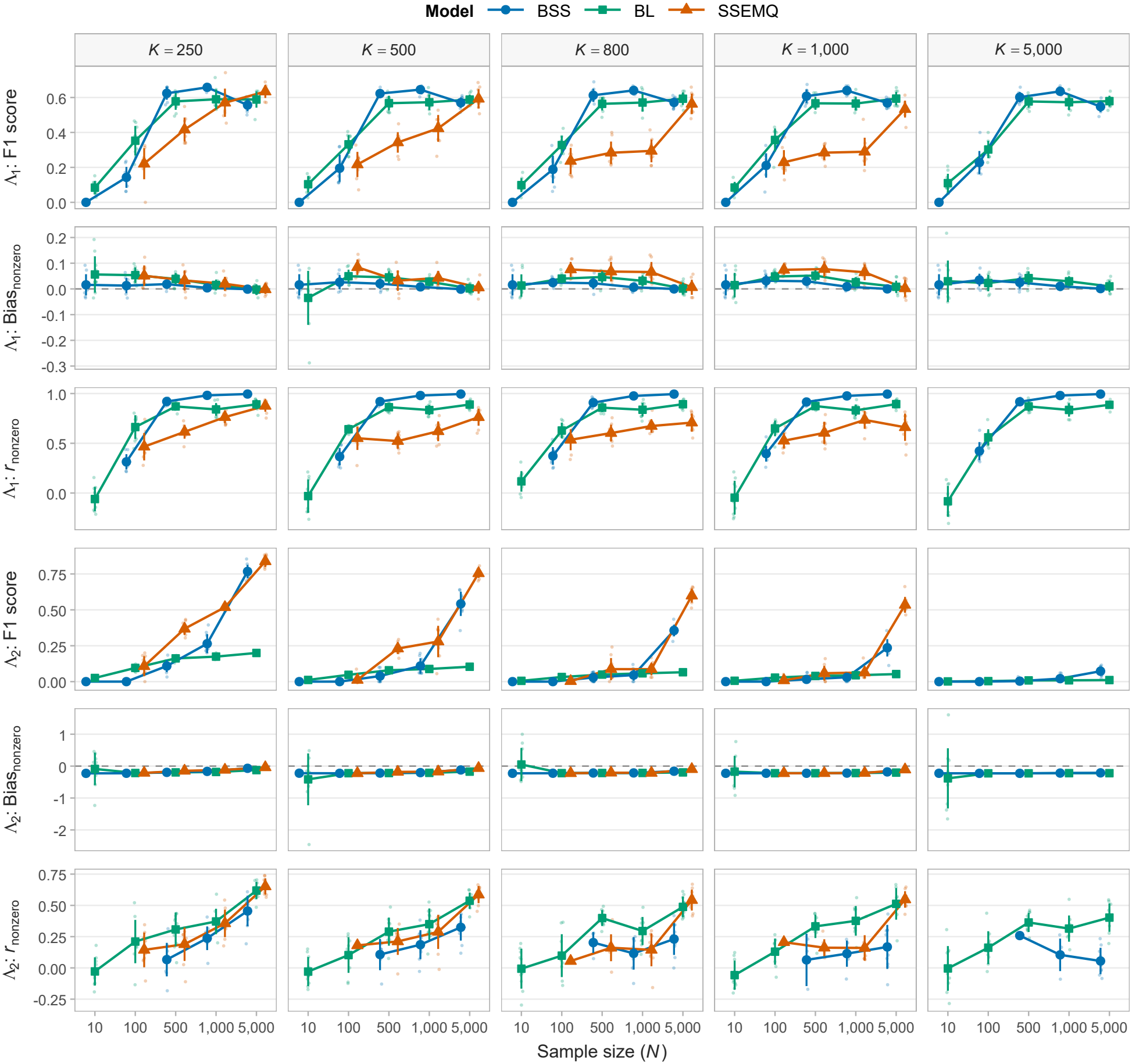
Secondary performance measures for the gene regulatory network (**Λ**_1_, upper three rows) and the eQTL matrix (**Λ**_2_, lower three rows): F1 score, mean signed error over the true non-zero effects (Bias_nonzero_; dashed line at zero) and Pearson correlation between true and estimated effects over the same entries (*r*_nonzero_). True effects estimated as zero are included. *r*_nonzero_ is undefined, and not shown, when every true effect was estimated as zero. Colors and symbols denotes different methods. BSS is the Bayesian spike-and-slab method. BL is the Bayesian Lasso method. SSEMQ is the sparse SEM for GRN inference and eQTL mapping (Zhou and Cai 2021). Scenarios in which `ssemQr` returned no output are not shown.

**Figure S3.**
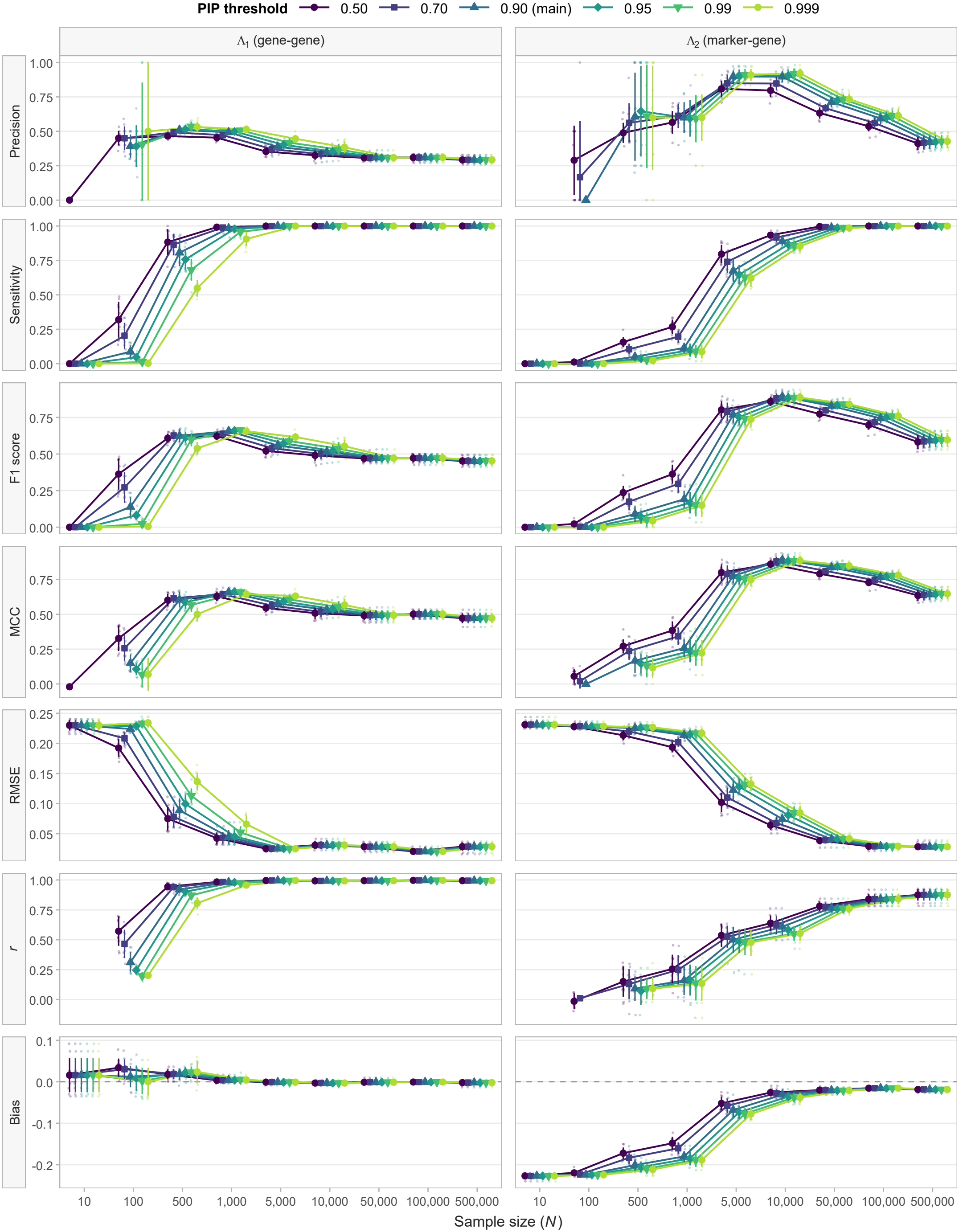
Effect of the posterior inclusion probability (PIP) threshold on the BSS method. Results are shown for simulated datasets with *K* = 250 markers. Columns correspond to the gene–gene effects (**Λ**_1_, left) and the marker–gene effects (**Λ**_2_, right), and the horizontal axis to sample size (*N*). Rows show precision, sensitivity, the Matthews correlation coefficient (MCC), and the root mean squared error over the true non-zero effects (RMSE_nonzero_). Colours and symbols denote the PIP threshold at or above which an association was declared present. Vertical bars are ±1 SD, and faint dots are individual replicates.

